# Rapid changes in biophysical properties of the cytoplasm generate cell-specific asymmetries during early embryo development

**DOI:** 10.64898/2026.12.21.775808

**Authors:** Yiming Peng, Hannah Clarke, Anders Aufderhorst-Roberts, Daisuke Takao, Tim Davies

## Abstract

The physical properties of the cytoplasm govern diffusion, reaction kinetics and macromolecular assembly, but whether they are regulated as cells differentiate and acquire distinct identities is unknown. Here we combine ultrabright genetically encoded multimeric nanoparticles (uGEMs) with lattice light-sheet microscopy to measure mesoscale cytoplasmic biophysical properties by tracking thousands of 200 Hz particle trajectories with single-cell resolution during early *Caenorhabditis elegans* development. uGEM mobility progressively decreases during early embryonic development, while a previously unrecognised anterior–posterior asymmetry emerges within minutes at the late two-cell stage, with sister blastomeres acquiring distinct physical states. This asymmetry requires cortical PAR polarity, an intact actin and microtubule cytoskeleton, and is modulated by myosin II activity, but is independent of the MEX-5/6 gradient and its downstream segregation of P granules and fate determinants, revealing distinct biochemical and physical outputs of cortical PAR polarity. Cytoplasmic mobility is therefore a programmed, cell-specific property, established downstream of cortical polarity on the timescale of a single cell cycle.

## Introduction

The cytoplasm of all cells is a complex, crowded, multicomponent material that is structured across numerous length scales. The mesoscale (10-100 nm) contains the cellular components on which many biological processes depend: ribosomes and polysomes, biomolecular condensates and the cytoskeleton networks (Fig. 1a). The proper functioning of these components depends on their ability to move and interact, and the crowding effect of their density and organisation impacts the behaviour of other molecular species, modulating diffusion-limited reactions, protein folding and the assembly of multiprotein complexes (Woodruff et al. 2017; Delarue et al. 2018). As such, understanding the mechanisms of cell function is contingent on understanding the physical properties of the cytoplasm at this scale (Urbanska and Guck 2024).

**Figure 1.**
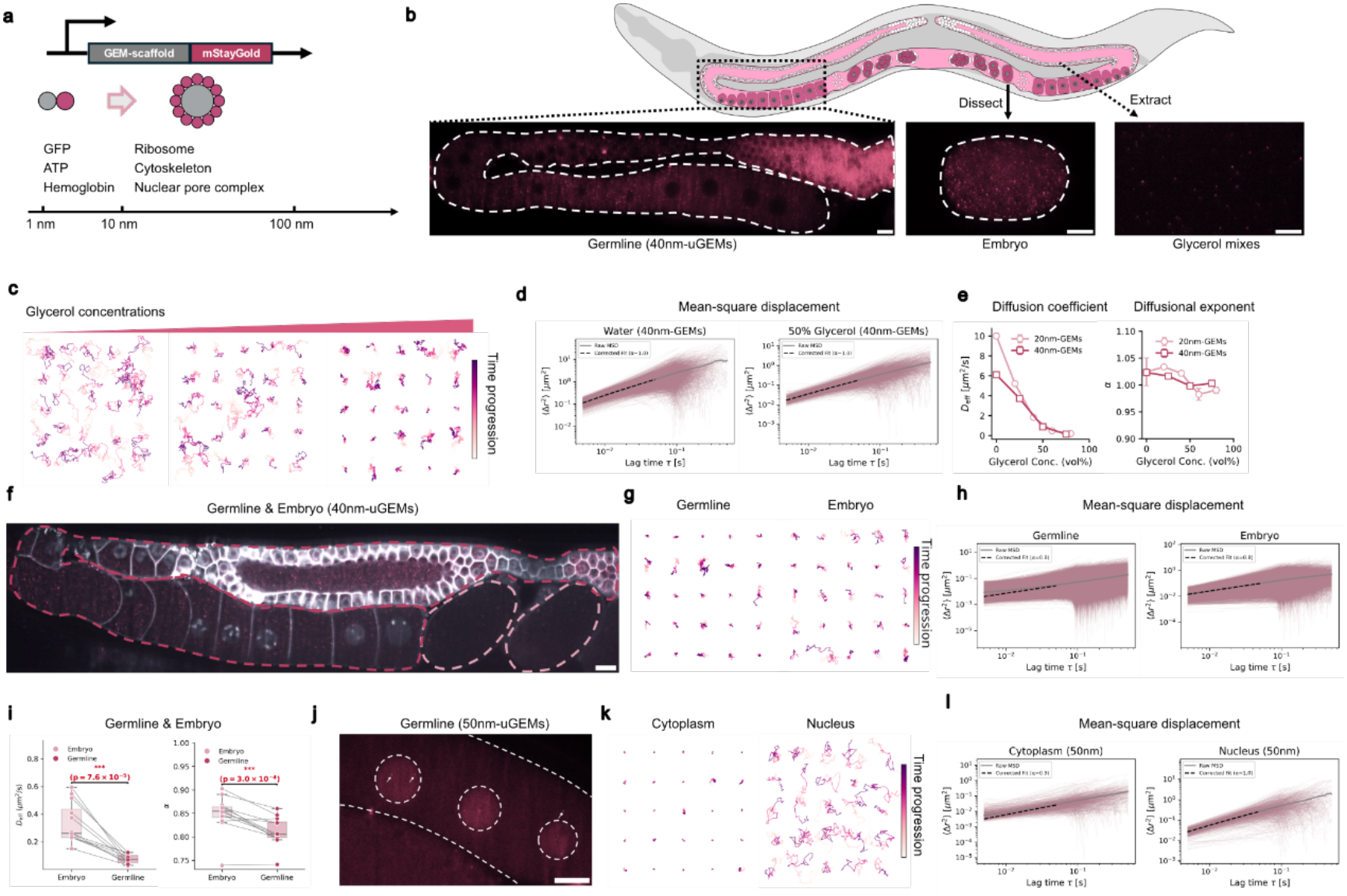
uGEMs enable mesoscale diffusion measurements across tissues and subcellular compartments in *C. elegans*. **a**, Schematic of the GEM scaffold fused to mStayGold, its assembly into fluorescent nanoparticles and the relevant length scales. **b**, Schematic of an adult hermaphrodite and fluorescence images of 40 nm uGEMs in the germline (left), in an isolated embryo (middle) and in glycerol mixes (right). Dashed outlines delineate the germline and the embryo. **c**, Illustrative 40 nm uGEM particle trajectories in solutions of increasing glycerol concentration (left to right), coloured by time. **d**, MSD curves for 40 nm uGEMs in water and in 50% glycerol; faint lines show individual-trajectory MSDs, solid lines ensemble MSDs, and dashed lines fits corrected for static localisation error. **e**, D_eff_ (left) and α (right) for 20 nm and 40 nm uGEMs across glycerol concentrations (n = 3; error bars, s.e.m.). **f**, Fluorescence image showing 40 nm uGEMs in red and mCherry::PH (plasma membrane) and mCherry::His-58 (histones) in white, in the germline and in embryos within an adult animal. Dashed outlines indicate the germline and embryo regions. **g**, Illustrative trajectories of 40 nm uGEMs in the germline (left) and in embryos (right), coloured by time. h, MSD curves for 40 nm uGEMs in the germline (left) and in embryos (right). **i**, Paired comparisons of D_eff_ (left) and α (right) between embryos and the germline (n = 12 animals; error bars, s.e.m.); exact P values are shown (two-sided paired t-test). **j**, Fluorescence image of developing oocytes in an animal expressing 50 nm uGEMs. Dashed outlines delineate the gonad edge and oocyte nuclei; arrows indicate nuclear uGEMs. **k**, Illustrative trajectories of 50 nm uGEMs in the oocyte cytoplasm (left) and nucleus (right), coloured by time. **l**, MSD curves for 50 nm uGEMs in the cytoplasm (left) and nucleus (right). Glycerol concentrations are volume percentages. Scale bars, 10 µm.

Measuring these properties in the cytoplasm is challenging. Whole-cell approaches such as atomic force microscopy, micropipette aspiration and deformability cytometry report the combined contribution of the cytoplasm and the actomyosin cortex (Urbanska and Guck 2024). In contrast, active and passive microrheology can observe movement of cytoplasmic tracer particles in response to applied forces or through passive diffusion, respectively (Wirtz 2009; Gupta, Li, and Guo 2019).However, these approaches have traditionally relied on injected tracers, which are invasive, limited in throughput and difficult to apply reproducibly across developmental stages (Daniels, Masi, and Wirtz 2006). To bypass these limitations, genetically encoded multimeric nanoparticles (GEMs) have been developed (Delarue et al. 2018; Hernandez et al. 2024). These are self-assembling particles of defined sizes (20, 40, 50 nm), built from a scaffold protein fused to a fluorescent protein. GEMs have been used to measure diffusion in cultured mammalian cells, E. coli, yeast and adult tissues of *C. elegans* (Delarue et al. 2018; Ding et al. 2025; Valverde-Mendez et al. 2025). These studies established that mesoscale mobility varies between cell types and organisms, and that it can be regulated, for example by mTORC1-dependent changes in macromolecular crowding (Delarue et al. 2018). However, these studies focus on specific cell types, and the question of how the cytoplasm changes as cell identity differentiates during development has not been addressed.

Embryos offer a way to investigate developmentally programmed changes in cytoplasmic biophysical properties directly. They are large, optically accessible and divide in a stereotyped sequence whose molecular regulators are well defined. Mechanical change during embryogenesis is well documented in tissues and at the cell’s cortex; during *Drosophila* gastrulation (Rauzi et al. 2015; Gomez et al. 2025), zebrafish axis elongation (Serwane et al. 2017; Mongera et al. 2018), the first division of the zebrafish and mouse zygote (Duch et al. 2020; Kickuth et al. 2026), and in the early *C. elegans* embryo (Koizumi et al. 2026). These are descriptions of tissue- or cell-scale change over minutes to hours; however, they do not determine if different cells can acquire distinct cytoplasmic biophysical properties during development. The *C. elegans* embryo is well suited to this question as cell-intrinsic and -extrinsic mechanisms generate cells of different identities early in development, including an anterior–posterior axis defined before first cleavage by PAR proteins, which in turn pattern cortical actomyosin and the asymmetric segregation of fate determinants (Hoege and Hyman 2013).

To investigate how cellular biophysical properties are regulated during development, we developed a model in which GEMs are expressed and stably assembled in the *C. elegans* germline cytoplasm before being inherited by oocytes and developing embryos. This enabled us to track thousands of particles per embryo and compare mesoscale diffusion behaviour across developmental stages and between individual cells.

## Results

### uGEMs enable measurements of mesoscale diffusion in the *C. elegans* germline and embryos

To investigate mesoscale diffusion in the *C. elegans* germline and early embryos, we fused the 20, 40, 50 nm genetically encoded multimeric nanoparticle (GEM) scaffold to monomeric StayGold (Delarue et al. 2018; Hernandez et al. 2024; Ivorra-Molla et al. 2024), to generate ultrabright GEMs (uGEMs) and expressed them using germline specific promotors (Fig. 1a).

After testing several promoters and 3ʹUTRs for GEMs expression, the 40 nm uGEMs with *mex-5* promoter and *fbf-2* 3ʹUTR showed the best performance in detecting individual particles in the germline and embryos, due to high expression in the distal gonad, but *fbf-2* 3ʹUTR mediated repression of expression in the proximal gonad (Merritt et al. 2008) (Fig. 1b, S1b, Supplementary Video 1, 2). Transgenes using the universal tbb-2 3ʹUTR showed expression occurred across the germline and resulted in an increased cytoplasmic background of monomeric uGEM subunits, although this was mitigated by partial depletion using RNAi targeting mStayGold (Fig. S2a). Although uGEMs are expressed in the gonad, they get inherited to the adult tissue (Fig. S1c). However, we did not detect an effect on brood size or viability (Fig. S1d). We used a lattice light-sheet microscope to image uGEMs, and by only acquiring a single focal plane, were able to track 2D uGEM movement at up to 200 frames per second. The photostability and high number of mStayGold monomers per GEM allowed us to track the uGEMs within an embryo for more than 100,000 frames (Supplementary Video 3).

To validate that we could accurately track uGEMs movement and characterise their effective mobility we purified assembled uGEMs from transgenic adult *C. elegans*, and tracked their movement in model Newtonian fluids (Fig. 1b), specifically mixtures of water and glycerol. From these timelapses, we extracted uGEM trajectories and calculated their effective diffusion coefficient (D_eff_) and diffusional exponent (α). In these purely viscous liquids, D_eff_ is inversely proportional to viscosity and α = 1. As expected, increasing viscosity by increasing the glycerol concentration reduced particle displacement (Fig. 1c). Plotting mean square displacement (MSD) and accounting for static localisation error (see Methods) allowed us to extract D_eff_ and α for each condition for 20 nm and 40 nm uGEMs (Fig. 1d–e). Static localisation error correction was particularly important at high glycerol concentrations, where uncorrected values of α fell below 1; while corrected estimates remained close to 1, as expected for particles in purely diffusive environment (Fig. S2a, b). This *in vitro* characterisation of uGEM diffusion demonstrates that our analysis workflow can resolve changes in uGEM mobility across a wide range of diffusive environments.

Having validated uGEMs tracking *in vitro*, we next characterised the 20, 40, 50 nm uGEMs in the one-cell embryo (Fig. S2c–e), calculating their diffusive behaviour. D_eff_ was highest for 20 nm uGEMs (0.74 ± 0.094 μm²/s) and lower for the 40 nm (0.38 ± 0.076 μm²/s) and 50 nm (0.34 ± 0.068 μm²/s) probes, and in all cases α ≈ 0.9 (Fig. S2f, g). As these are constrained, subdiffusive environments (α < 0.9), D_eff_ represents an effective mobility parameter rather than the conventional diffusion coefficient. As D_eff_ is inversely proportional to a particle’s hydrodynamic radius, these results act to validate our uGEM analysis pipeline, and do not show evidence of the two differently constrained populations seen in adult tissues (Ding et al. 2025). These measurements provided a baseline for comparing uGEM mobility between different cellular environments.

*C. elegans* adults produce both oocytes and sperm, self-fertilising the oocytes and giving rise to developing embryos that remain in the adult for several hours. To determine how the cytoplasmic environment changes during the oocyte-to-embryo transition, we imaged 40 nm uGEMs within adult animals, tracking uGEM diffusion in the germline (oocytes and syncytial germline) and the unlaid embryos (Fig. 1f). Particle trajectories covered a larger spatial range in embryos than in the germline and the corresponding MSD curves reflected this difference (Fig. 1g, h). Paired comparisons from regions within the same worm showed higher D_eff_ in embryos (D_eff_ = 0.34 μm²/s) compared to the germline (D_eff_ = 0.08 μm²/s), accompanied by a small increase in α (Fig. 1i). To rule out a trajectory length-dependent bias, we compared D_eff_ and α across frame ranges; both were essentially flat between 20 and 60 frames in either tissue, and the difference between tissues was evident at all lengths examined (Fig. S2c). Thus, the cytoplasm undergoes a transition during fertilization, becoming both less viscous and less constrained.

Although the majority of uGEMs remain in the cytoplasm, occasionally the 50 nm uGEMs were able to enter the nucleus of meiotic oocytes (Fig. 1j), presumably as monomers prior to assembly. Likely this is due to weak nuclear localisation in mStayGold, which also localises to the nucleus (Fig. S1e).We took advantage of these nuclear uGEMs to measure diffusion in the nucleus, as the cytoplasm and nucleoplasm have previously been shown to have different biophysical properties (Shu et al. 2022; Vos et al. 2026). It was immediately clear that nuclear uGEM trajectories covered a much larger spatial range than cytoplasmic trajectories (Fig. 1k). Similarly, the corresponding MSD curves showed greater particle displacement in the nucleus (Fig. 1l), with D_eff_ = 1.2 µm²/s and α ≈ 1.0, compared with D_eff_ = 0.1 µm²/s and α ≈ 0.9 in the cytoplasm, suggesting the condensed meiotic chromosomes result in an unconstrained and highly diffusive nucleus. Consistent with this, active microrheology of starfish and jellyfish oocytes found the nucleoplasm to be more than an order of magnitude softer than the cytoplasm at the micron length scale (Vos et al. 2026).

### uGEM diffusion slows during early embryogenesis as anterior–posterior differences increase

Having established uGEM-based measurements in the germline and one-cell embryo, we next examined how diffusion varies within embryos and changes during development.

The *C. elegans* zygote is highly spatially organised, including asymmetries in protein function and localisation, cytoskeletal density, and condensate localisation. Therefore, we hypothesised that these may give rise to subcellular differences in uGEM movement.

We imaged 40 nm uGEM diffusion in one-cell zygotes (staged between nuclear envelope breakdown (NEBD) and anaphase) and segmented them into six concentric rings (Fig. 2a), with the smallest being at the centre, and the largest at the cortex. While D_eff_ measurements in the five outer regions overlapped, the innermost region, likely containing recently released nucleoplasm, showed a wide range of D_eff_ values. In some embryos this inner D_eff_ was 2-3x higher than in outer segments (Fig. 2a).

**Figure 2.**
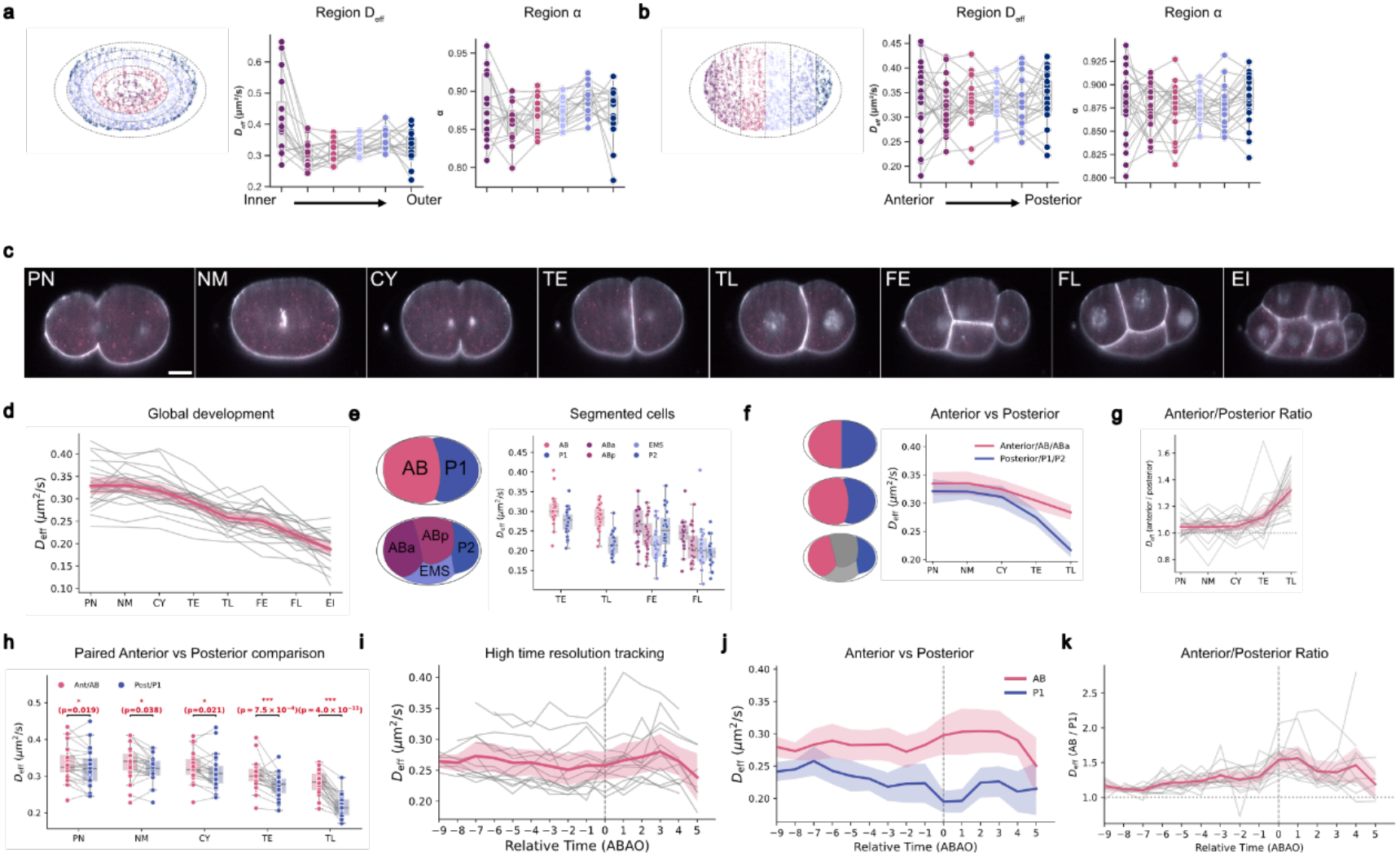
Developmental slowing of uGEM diffusion and increasing anterior–posterior asymmetry. **a**, Spatial analysis of diffusion in one-cell embryos using concentric regions ordered from inner to outer. Particle trajectories are shown at left, followed by D_eff_ and α for each region; lines connect regions within the same embryo. **b**, As in a, for successive regions along the anterior–posterior axis. **c**, Fluorescence images of a single embryo progressing through the eight developmental stages; uGEMs are shown in red and membrane and histone markers in white. **d**, Whole-embryo D_eff_ across development; thin grey lines are individual embryos, the solid line the mean and the shaded band the 95% CI (n = 24 embryos). **e**, Schematics of the two-cell and four-cell embryos and the corresponding cell-resolved D_eff_ measurements in AB and P1, and in ABa, ABp, EMS and P2. **f**, Schematics of the anterior and posterior regions or cells compared, and the corresponding D_eff_ profiles. **g**, Anterior-to-posterior D_eff_ ratios across development; thin lines are individual embryos. **h**, Paired comparisons of anterior and posterior D_eff_ at PN, NM, CY, TE and TL; exact P values are shown (two-sided paired t-tests; error bars, s.t.d.). **i–k**, Higher time resolution profiles of whole-embryo D_eff_ (i), D_eff_ in the regions labelled AB and P1 (j) and their ratio (k), aligned to AB anaphase onset (ABAO; t = 0 min). Vertical dashed lines mark AB anaphase onset; horizontal dotted lines in g and k mark a ratio of 1. Developmental stages are pronuclei (PN), nuclear-envelope breakdown to metaphase (NM), cytokinesis (CY), early two-cell (TE), late two-cell (TL), early four-cell (FE), late four-cell (FL) and eight-cell (EI). Scale bar, 10 µm.

The *C. elegans* zygote cytoplasm is highly asymmetric on the anterior–posterior axis, with multiple protein gradients regulated by cortical PAR proteins and cytoplasmic MEX-5/6, and with a posterior rich in P granule condensates. We hypothesised that these would cause an anterior–posterior variation in diffusion, so we re-segmented one-cell embryos into six regions on the anterior–posterior axis (Fig. 2b). However, across the length of the zygote, there was no variation between these segments for D_eff_ or α (Fig. 2b).

To determine how cytoplasmic biophysical properties change during early embryonic development, we tracked 40 nm uGEM diffusion at developmental timepoints from the one-cell to the eight-cell stage (Fig. 2c, d). Despite variation between embryos, the mean D_eff_ decreased over this developmental time, consistent with a recent study showing cytoplasm stiffening (Koizumi et al. 2026). Separate analyses of 40 nm and 50 nm uGEMs expressed using the *tbb-2* 3ʹUTR also replicated this decline during development (Supplementary Fig. S3a, f).

To determine how this overall decline was distributed between cells, we measured D_eff_ separately in AB and P1 at the two-cell stage and in ABa, ABp, EMS and P2 at the four-cell stage (Fig. 2e). Cell-resolved measurements revealed differences that were obscured by the whole-embryo average. In particular, D_eff_ was lower in P1 than in AB, and the separation between these cells increased from the early to the late two-cell stage. Comparing anterior and posterior regions or cells across development likewise showed a larger decline on the posterior side, resulting in an increased anterior-to-posterior D_eff_ ratio (Fig. 2f, g), a phenomenon we term anterior–posterior diffusion asymmetry. Comparing paired anterior and posterior domains from within the same embryo showed only a weak anterior–posterior bias during the one-cell stage, but revealed a pronounced difference between AB and P1 at the two-cell stage (Fig. 2h).

The additional analyses using 40 nm and 50 nm uGEMs expressed with the alternate *tbb-2 3ʹUTR* also showed an increase in the anterior-to-posterior D_eff_ ratio starting at the two-cell stage (Supplementary Fig. S3b–e, g). These independent datasets confirm that anterior–posterior diffusion asymmetry increases during early development. To analyse the emergence of this asymmetry, we imaged embryos repeatedly over the two- to four-cell transition, imaging in 20 seconds bursts every minute to provide a repeated snapshot of uGEM diffusion. This allowed us to precisely synchronise the recordings, which we aligned to anaphase onset in the AB cell (ABAO, t = 0 min; Fig. 2i–k). As this higher time resolution, showed that in the P1 cell D_eff_ decreased over its cell cycle (occurring from −6 min to 1 min), while in the AB cell D_eff_ remained constant and then slightly increases after anaphase onset. Combined, this caused anterior-to-posterior D_eff_ ratio to increase before AB anaphase onset and remain elevated in as the cells divided (Fig. 2k).

Finally, as the asymmetry in diffusion is minimal at the one-cell stage, and only increases after the first division, we hypothesised that its emergence requires formation of distinct cells. To block this, we inhibited cytokinesis by using RNAi to deplete ZEN-4, an essential protein for zygotic cell division. We compared the developmental profiles when cytokinesis was compromised by ZEN-4 depletion (Supplementary Fig. S3h–j). Both control and *zen-4(RNAi)* conditions showed an overall reduction in D_eff_ across a time equivalent to the four-cell stage. The emergence of the anterior-to-posterior D_eff_ ratio was attenuated by *zen-4(RNAi)*, suggesting that while the overall diffusion slowing still occurs, the development of anterior–posterior asymmetry requires completion of cell division (Fig. Si, j).

Together, these results identify a developmental decline in uGEMs mobility accompanied by increasingly distinct anterior and posterior diffusion environments.

### PAR perturbation attenuates anterior–posterior diffusion asymmetry

Partitioning defective (PAR) proteins are important for anterior–posterior polarity establishment, and the downstream phase separation and fate determination in the *C. elegans* zygote and early embryos (Hoege and Hyman 2013). We hypothesised that emergence of the anterior–posterior diffusion asymmetry would also be regulated by the PAR protein system, so asked whether it was sensitive to perturbation of PAR proteins We compared 40 nm uGEM diffusion in control embryos and following *par-2*(RNAi) or *par-6*(RNAi), monitoring development from the one-cell to the late four-cell stage (Fig. 3a). Whole-embryo D_eff_ decreased across the sampled stages in all three groups (Fig. 3b). Thus, PAR-mediated polarity is not required for the overall developmental decline in diffusion.

**Figure 3.**
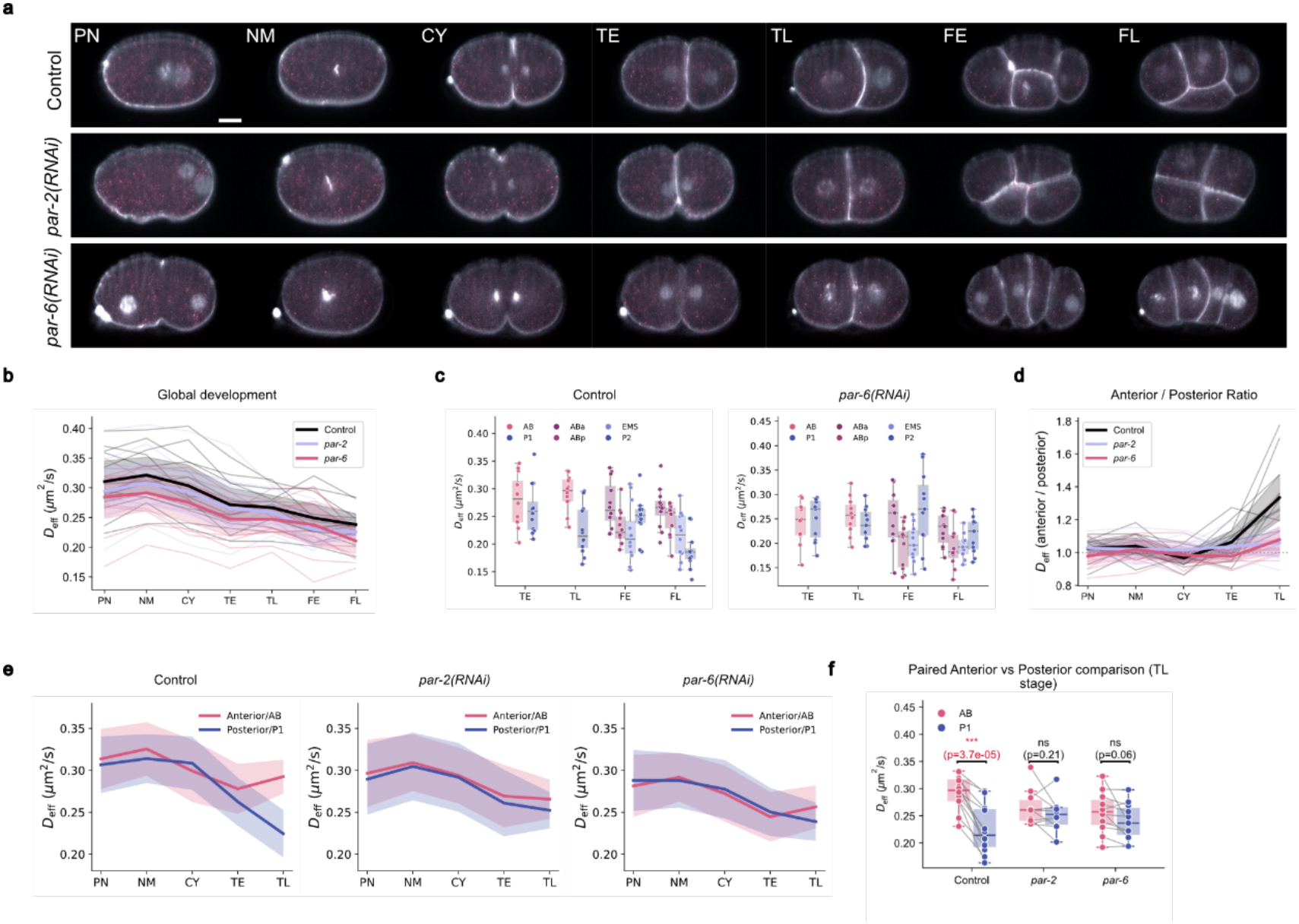
PAR perturbation attenuates the anterior–posterior diffusion asymmetry. **a**, Fluorescence images of control, *par-2(RNAi)* and *par-6(RNAi)* embryos at each developmental stage; uGEMs are shown in red and membrane and histone markers in white. **b**, Whole-embryo D_eff_ across development for the three groups; thin lines are individual embryos, the solid line the mean and the shaded band the 95% CI. **c**, Cell-resolved D_eff_ in AB and P1 at TE and TL, and in ABa, ABp, EMS and P2 at FE and FL, for control and *par-6(RNAi)* embryos. **d**, Anterior-to-posterior D_eff_ ratios across development; the dotted line marks a ratio of 1. **e**, Anterior/AB and posterior/P1 D_eff_ profiles for each group. **f**, Paired comparisons of anterior and posterior D_eff_ at TL for each group; exact P values are shown (two-sided paired t-tests; error bars, s.t.d.) and ns, not significant. Developmental stages are pronuclei (PN), nuclear-envelope breakdown to metaphase (NM), cytokinesis (CY), early two-cell (TE), late two-cell (TL), early four-cell (FE) and late four-cell (FL). n = 12 (control), 10 (*par-2(RNAi)*) and 11 (*par-6(RNAi)*) embryos. Scale bars, 10 µm.

Due to the difficulty in distinguishing blastomeres in *par-2* knockdowns, we compared the cell variation only in control and *par-6(RNAi)* groups (Fig. 3a). Cell-resolved measurements showed that although the D_eff_ still varied between cells, the overall pattern was lost when polarity was disrupted. As previously, the anterior-to-posterior D_eff_ ratio increased at later stages in control embryos, whereas the ratios in the *par-2*(RNAi) and *par-6*(RNAi) groups remained close to one (Fig. 3d). The corresponding anterior and posterior profiles likewise showed a smaller separation under PAR perturbation than in controls, with anterior cells now showing a clear decrease in D_eff_ (Fig. 3e). Finally, we compared the D_eff_ of paired AB and P1 cells from each embryo at the late two-cell stage (Fig. 3f). In controls, AB had higher D_eff_ than P1, while this was lost in PAR-2 or PAR-6 depleted embryos.

These observations demonstrate a contribution of PAR-dependent processes to the establishment of distinct anterior and posterior diffusion environments, while showing that overall diffusion slowing persists even when PAR mediated polarity is disrupted.

### Diffusion asymmetry persists after depletion of cytoplasmic protein gradient or P granules

Cortical PARs induce the cytoplasmic A/P polarity by regulating the local diffusion of the RNA binding proteins Muscle Excess 5 (MEX-5), setting up a cytosolic gradient along the anterior–posterior axis (Daniels et al. 2010). In conjunction with Polo Like Kinase (PLK-1), this MEX-5/6 gradient regulates posterior localisation of fate determinants and phase-separated P granules (Brangwynne et al. 2009; Kemphues 2000; Vaudano et al. 2024). We hypothesised that the loss of anterior–posterior uGEM diffusion asymmetry in *par-2*(RNAi) and *par-6*(RNAi) embryos was due to disruption of these gradients and posterior phase-separated condensates. To test this, we used RNAi to deplete to MEX-5/6 directly, as well as MEG-3 and MEG-4, the intrinsically disordered proteins required for P granule phase separation (Putnam et al. 2019; Wu et al. 2019), and validated the knockdowns using fluorescent reporters (Fig. 4a, S4).

**Figure 4.**
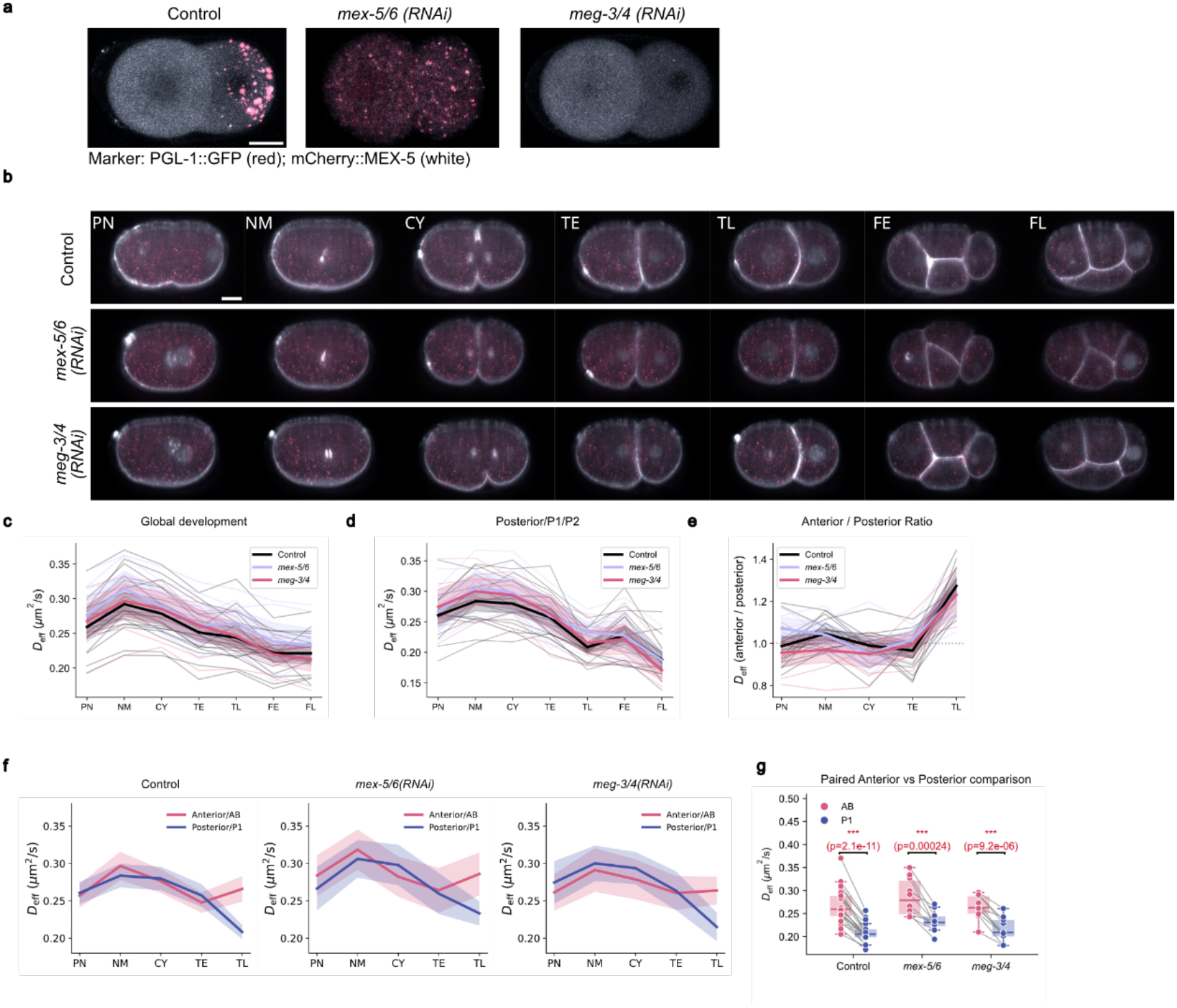
Anterior–posterior diffusion asymmetry persists after depletion of the MEX-5/6 gradient or of P granules. **a**, Fluorescence images of two-cell embryos in control, *mex-5/6(RNAi)* and *meg-3/4(RNAi)* embryos, P granules (PGL-1::GFP) are shown in red and MEX-5 (mCherry::mex-5) in white. **b**, Fluorescence images of control, *mex-5/6(RNAi)* and *meg-3/4(RNAi)* embryos at each developmental stage; uGEMs are shown in red and membrane and histone markers in white. **c**, Whole-embryo D_eff_ across development for the three groups. **d**, D_eff_ in the posterior region over development. **e**, Anterior-to-posterior D_eff_ ratios across development; the dotted line marks a ratio of 1. **f**, Anterior/AB and posterior/P1 D_eff_ profiles for each group. **g**, Paired comparisons of anterior and posterior D_eff_ at TL for each group; exact P values are shown (two-sided paired t-tests; error bars, s.t.d.). Developmental stages are pronuclei (PN), nuclear-envelope breakdown to metaphase (NM), cytokinesis (CY), early two-cell (TE), late two-cell (TL), early four-cell (FE) and late four-cell (FL). Shaded bands are 95% CI. n = 22 (control), 10 (*mex-5/6(RNAi)*) and 10 (*meg-3/4(RNAi)*) embryos. Scale bars, 10 µm.

We tracked 40 nm uGEM diffusion following *mex-5/6*(RNAi) or *meg-3/4*(RNAi) from the one-cell to the late four-cell stage (Fig. 4b). Mean whole-embryo D_eff_ showed an overall decrease in all three groups, with some variation at the earlier stages (Fig. 4c). Diffusion in the posterior region and subsequently in P1 and P2 also declined in control, *mex-5/6(RNAi)* and *meg-3/4*(RNAi) embryos (Fig. 4d).

As in controls, the anterior-to-posterior D_eff_ ratio increased at later stages in both MEX-5/6 and MEG-3/4 depleted embryos (Fig. 4e). Similarly, anterior and posterior profiles separated during the two-cell stage, with lower D_eff_ in P1 than in AB (Fig. 4f). Paired late two-cell measurements retained an AB–P1 difference in each group (Fig. 4g).

These results separate two classes of perturbation. Depleting the PAR proteins reduced the anterior–posterior diffusion asymmetry, whereas depleting the MEX-5/6 gradient or removing P granules left it intact. This suggests that uGEM diffusion asymmetry is not a downstream readout of the cytoplasmic determinants that pattern the anterior–posterior axis. To test this directly, we depleted the posterior fate determinants PIE-1 and POS-1 which are segregated to the germline lineage and act there to repress somatic fate (Mello et al. 1996; Tabara et al. 1999). Knockdown was confirmed by loss of GFP::PIE-1 and GFP::POS-1 signal (Fig. S5a–c). Neither depletion abolished the developmental decline in D_eff_, the increase in the anterior-to-posterior D_eff_ ratio, or the paired AB–P1 difference at the late two-cell stage (Fig. S5d–g). The anterior–posterior diffusion asymmetry therefore persists when the posterior fate determinants are removed, consistent with it being independent of the biochemical anterior–posterior gradients that specify condensate content and germline fate in posterior cells.

### Cytoskeletal integrity is required for the anterior–posterior diffusion asymmetry

Actomyosin is distributed asymmetrically in early *C. elegans* embryos, being enriched in the zygote anterior in a PAR-dependent manner. This asymmetric enrichment is inherited by the daughter AB cell, and confers mechanical stiffness on the cell cortex, making it an attractive candidate for a cause of cell mechanics that can vary between cells.

We therefore sought to perturb myosin II (NMY-2) function in uGEM strains. Because NMY-2 is essential for cytokinesis, we used partial NMY-2 depletions to weaken myosin function, but still permit division and embryo development. To hyperactivate myosin, we depleted MEL-11, the myosin light chain phosphatase that normally downregulates NMY-2 function (Piekny and Mains 2002).

Across early development, the whole-embryo D_eff_ in *nmy-2*(RNAi) and *mel-11*(RNAi) embryos was close to that of controls and showed the decline seen in other conditions (Fig. 5b). The anterior-to-posterior ratio showed an increase in *mel-11*(RNAi), but not *nmy-2*(RNAi), embryos (Fig. 5c-f). Intriguingly, in *nmy-2(RNAi)* embryos the posterior D_eff_ declined at the late two-cell stage, suggesting that although the anterior-to-posterior D_eff_ ratio is present, the posterior decline is absent; a contrast to other conditions. Further, depletion of NMY-2 in the alternative *tbb-2 3ʹUTR* strain (Fig S7j-l) does partially disrupt the anterior–posterior diffusion asymmetry. Together, these results indicate that myosin may have some role, as depletion and hyperactivation seem to impact diffusion asymmetry, though this is difficult to discern with chronic and partial RNAi depletions.

**Figure 5.**
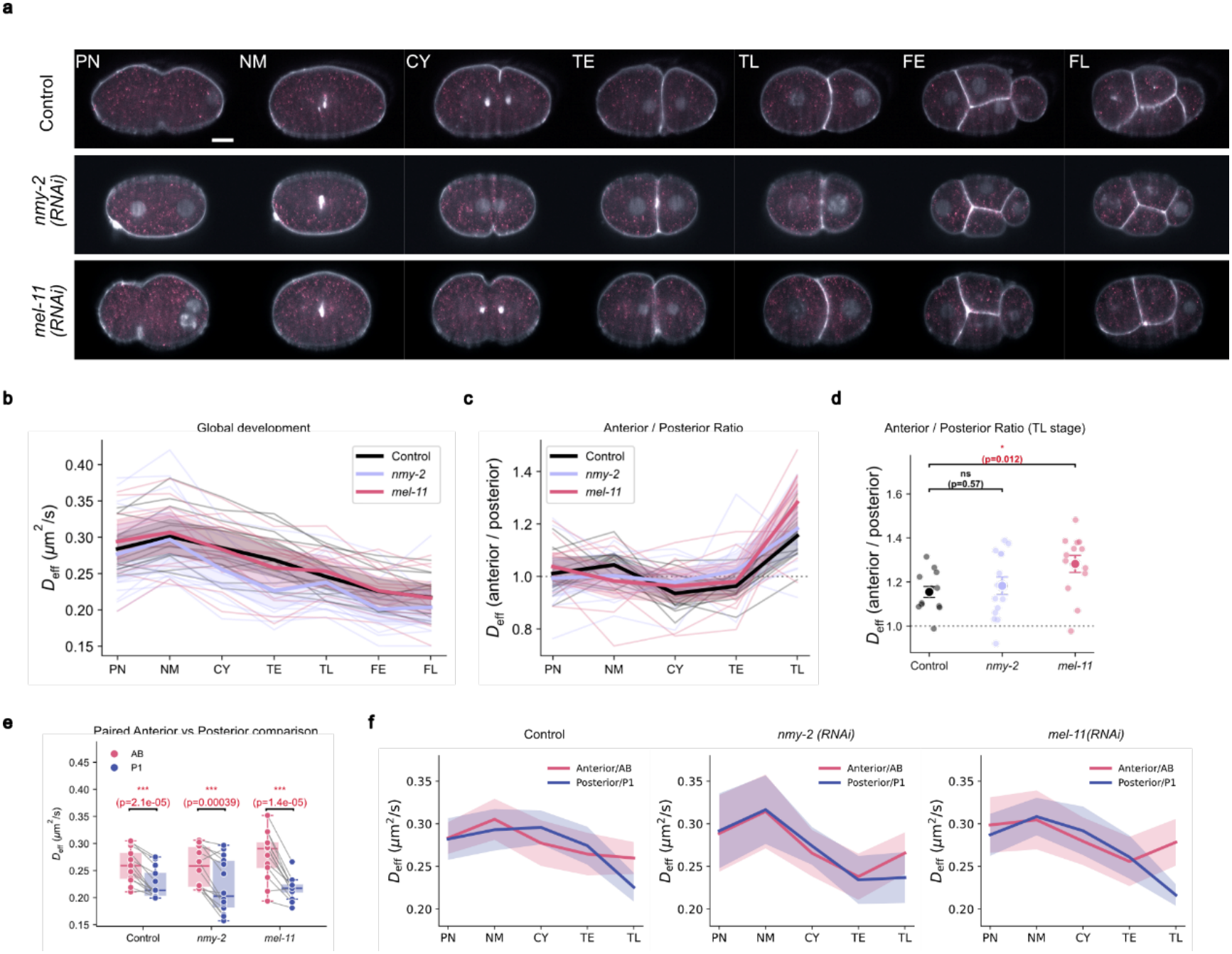
Myosin II activity modulates the anterior–posterior diffusion asymmetry. **a**, Fluorescence images of control, *nmy-2(RNAi)* and *mel-11(RNAi)* embryos at each developmental stage; uGEMs are shown in red and membrane and histone markers in white. b, Whole-embryo D_eff_ across development for the three groups. **c**, Anterior-to-posterior D_eff_ ratios across development; the dotted line marks a ratio of 1. **d**, Anterior-to-posterior D_eff_ ratio at TL in control, *nmy-2(RNAi)* and *mel-11(RNAi)* embryos; exact P values are shown (two-sided t-tests; error bars, s.e.m.). **e**, Paired comparisons of anterior and posterior D_eff_ at TL for each group; exact P values are shown (two-sided paired t-tests; error bars, s.t.d.). **f**, Anterior/AB and posterior/P1 D_eff_ profiles for control, *nmy-2(RNAi)* and *mel-11(RNAi)* embryos. Developmental stages (Gallo et al. 2010)are pronuclei (PN), nuclear-envelope breakdown to metaphase (NM), cytokinesis (CY), early two-cell (TE), late two-cell (TL), early four-cell (FE) and late four-cell (FL). Shaded bands are 95% CI. n = 13 (control), 14 (*nmy-2(RNAi)*) and 13 (*mel-11(RNAi)*) embryos. Scale bars, 10 µm.

To avoid these confounding effects, we wanted to perturb actomyosin acutely. To do this we permeabilised embryos with *perm-1(RNAi)* and applied the F-actin inhibitor latrunculin A at the late two-cell stage (Carvalho et al. 2011).We observed that 50 nM and 500 nM latrunculin A didn’t significantly increase overall particle diffusion (Fig. 6a). When comparing the anterior-to-posterior D_eff_ ratio and paired comparison between the AB and P1 cells, 50 nM latrunculin A, only had a weak effect (Fig. 6b, c). However, treatment with 500 nM latrunculin A, was able to equalise D_eff_ values between paired AB and P1 cells. Unlike standard embryo imaging which uses an agar pad to hold embryos in place, these drug treatment experiments were performed in SecureSeal chambers, to eliminate potential buffer exchange between agar pad and the medium. These spacer chambers also prevent the slight embryo compression seen when using the agar pad method. As embryo compression is known effect to actomyosin movement (Singh et al. 2019) we repeated the experiment using the standard agar pad method. Intriguingly under these conditions the lower latrunculin A concentration had a stronger effect (Fig. S6a–c). Therefore, disrupting the F-actin network reduces the anterior–posterior asymmetry without a comparable change in mean cytoplasmic mobility.

**Figure 6.**
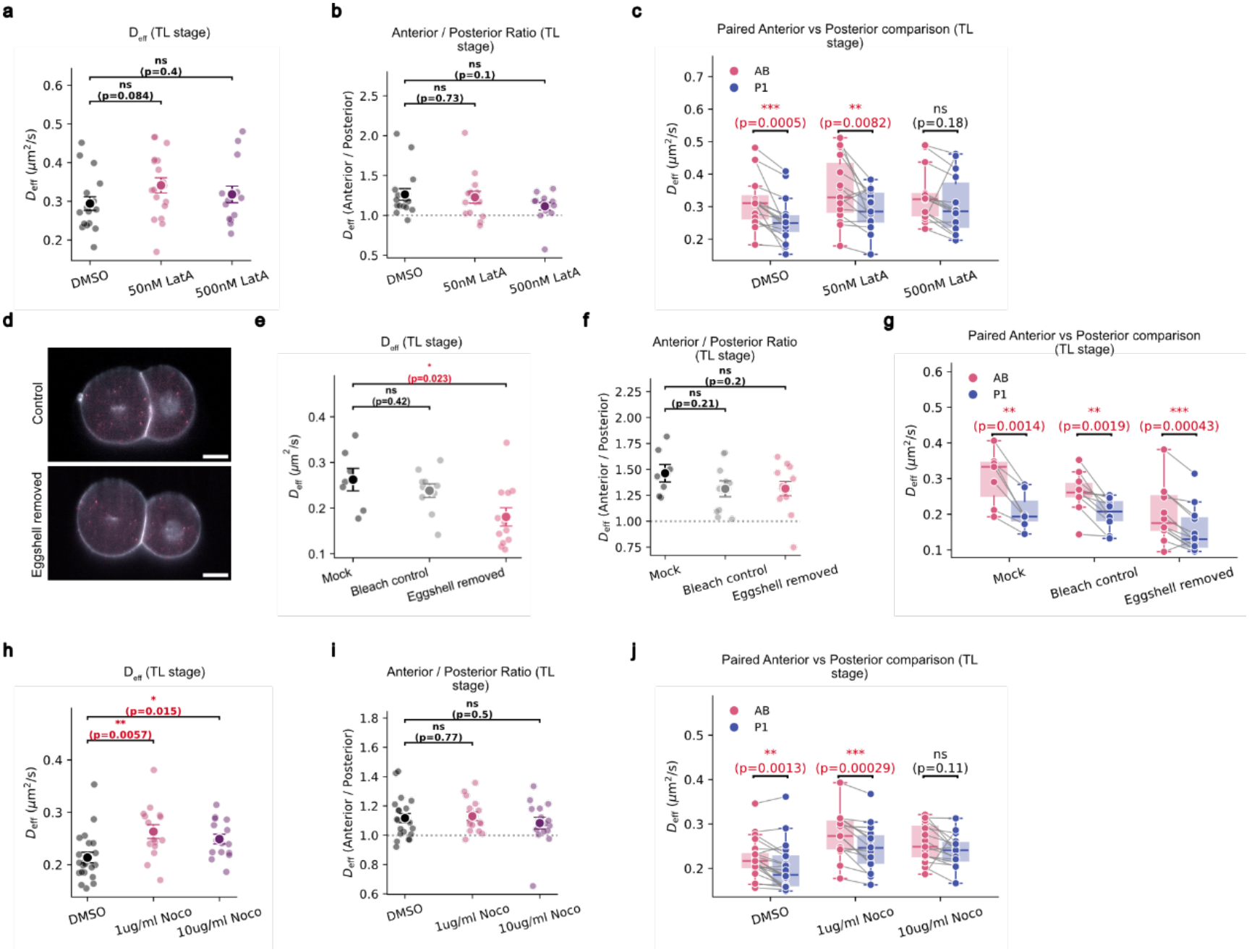
The actin meshwork and microtubules are required for the anterior–posterior diffusion asymmetry. **a-c**, Late two-cell D_eff_ (a), anterior-to-posterior D_eff_ ratio (b) and paired AB–P1 D_eff_ (c) in DMSO, 50 nM or 500 nM latrunculin A treated embryos. **d**, Illustrative two-cell embryos before (control) and after eggshell removal; uGEMs are shown in red and membrane and histone markers in white. **e–g**, As in a–c, Late two-cell D_eff_ (e), anterior-to-posterior D_eff_ ratio (f) and paired AB–P1 D_eff_ (g) in mock-treated, bleach-control and eggshell-removed embryos. **h–j**, As in b–d, for embryos treated with DMSO, 1 µg ml⁻¹ or 10 µg ml⁻¹ nocodazole. P values are displayed in a, b, c, e, f, g, h, i and j. Comparisons between conditions (a, b, e, f, h, i) are two-sided Welch’s t-tests; paired AB–P1 comparisons (c, g, j) are two-sided paired t-tests. Error bars are s.e.m. Horizontal dotted lines in b, f and i mark a ratio of one. n = 17 (DMSO), 18 (50 nM latrunculin A) and 14 (500 nM latrunculin A); 8 (mock), 11 (bleach control) and 12 (eggshell removed); 21 (DMSO), 15 (1 µg ml⁻¹ nocodazole) and 15 (10 µg ml⁻¹ nocodazole). Scale bars, 10 µm.

Because branched and linear actin networks may contribute differently, we used RNAi to deplete CYK-1 and ARX-2, which respectively nucleate linear and branched F-actin networks (Fig. S6d–f). Single *cyk-1(RNAi)* and *arx-2(RNAi)* resulted in minimal decreases in whole-embryo D_eff_, while the anterior-to-posterior ratio and the paired AB–P1 difference remained unchanged from control. However, in double *cyk-1/arx-2(RNAi)* embryos the paired AB–P1 difference was no longer significant (Fig. S6f), consistent with a requirement for both branched and linear actin populations in the anterior–posterior diffusion asymmetry.

In a normal embryo, AB’s enrichment of actomyosin gives it a higher cortical tension, allowing it to press into the P1 cell which is constrained by the eggshell (Fujita and Onami 2012). This heterogeneity in cortical tension is lost in PAR depletion and by perturbation of actomyosin, both of which reduce the anterior–posterior diffusion asymmetry. Therefore, we proposed that cortical tension mediated pressing of AB into P1 could act to generate this asymmetry. To investigate this, we removed the eggshell, releasing the compression imposed on blastomeres by the eggshell and by neighbouring cells (Fig. 6d) (Yamamoto et al. 2026).

Overall diffusion in eggshell-removed embryos was slightly reduced compared to mock-treated and bleach-control embryos (see Methods for details) (Fig. 6e, f), however the D_eff_ ratio between AB and P1 cells at the late two-cell stage was unchanged (Fig. 6c). The paired AB–P1 difference remained detectable in mock-treated, bleach-control and eggshell-removed embryos (Fig. 6g). Reducing cell–cell compression therefore does not equalise diffusion, arguing that although actomyosin may play a role in anterior–posterior diffusion asymmetry, it is not due to heterogenous cortical tension between cells.

Finally, interaction between F-actin networks and microtubules has been shown to regulate cytoplasmic mechanics during zebrafish cytokinesis (Kickuth et al. 2026). Therefore, we asked whether microtubules contribute to the changes the differences in uGEM diffusion between anterior and posterior cells. The microtubule depolymerase nocodazole increased whole-embryo D_eff_ (Fig. 6h), and had limited effect on the anterior-to-posterior D_eff_ ratio (Fig. 6i).

However, when comparing diffusion in paired AB–P1 cells from embryos treated with 10 µg ml⁻¹ nocodazole, the asymmetry was lost (Fig. 6j). Stabilising microtubules with taxol, by contrast, changed neither whole-embryo D_eff_ nor the anterior-to-posterior ratio, and the difference persisted at both concentrations (Fig. S6g–i). Together these data indicate that the presence of a microtubule network, rather than precise microtubule stability itself, contributes to the anterior–posterior diffusion asymmetry.

Collectively, these perturbations show that the cell-specific anterior–posterior asymmetry in cytoplasmic mobility requires cortical polarity and an intact cytoskeleton.

## Discussion

Our development of uGEMs allowed us to probe the cytoplasm at length scales of 20-50 nm in multiple cellular contexts in the germline and during early embryo development. This approach enabled robust, cell-specific measurements of mesoscale cytoplasmic mobility, revealing dynamic changes during early *C. elegans* development, with distinct physical states emerging between blastomeres. We identify an anterior–posterior diffusion asymmetry that emerges during the two-cell stage and strengthens over later divisions. Cells in the early embryo are already known to differ through a range of cell-autonomous and non-autonomous mechanisms, giving rise to biochemically and morphologically distinct cells. Here were show that the cytoplasm of these cells takes on distinct biophysical properties at the mesoscale.

The approximately fourfold increase in uGEM mobility between oocytes and zygotes, followed by a progressive decline during early embryogenesis, indicates that the physical properties of the cytoplasm can change substantially over short developmental timescales. This dynamic regulation is exemplified by the emergence of cell-specific asymmetries at the two- and four-cell stages, when individual blastomeres acquire distinct diffusive properties within minutes. How these changes occur on such a short timescale remains unclear. In the zygote, polarised phosphorylation and local concentration gradients can affect mobility at shorter length scales (Griffin, Odde, and Seydoux 2011; Wu, Zhang, and Griffin 2015), yet disrupting these pathways did not substantially alter the overall developmental changes in mesoscale mobility.

The cytoskeleton is well positioned in terms of both its dynamics and length scale to regulate changes in uGEM mobility, and previous studies have demonstrated that actin and microtubule organisation can influence diffusion (Anderson et al. 2019; Carlini et al. 2020; Kickuth et al. 2026). However, although depolymerisation of actin and microtubules disrupted the anterior–posterior diffusion asymmetry, overall cytoplasmic mobility was relatively unaffected. This suggests that actin and microtubule organisation contribute to the spatial patterning of mesoscale cytoplasmic mobility without being major determinants of its overall magnitude, consistent with similar observations in yeast (Garner et al. 2022).

To probe the mechanism behind this asymmetry, it is important to consider the physical changes reflected in our measurements. Across early embryo development, the diffusional exponent α stays close to 0.9 and varies little, whereas D_eff_ decreases substantially, consistent with increased resistance to particle movement without a major change in the underlying character of diffusion. Differences in cortical contractility could alter intracellular crowding by changing cell geometry or the distribution of cytoplasmic components, thereby influencing mesoscale diffusion (Lemière and Chang 2023). However, the persistence of the asymmetry following removal of the compression from neighbouring cell suggests that any such mechanism must be predominantly cell-autonomous.

Our findings reveal that cortical PAR polarity regulates not only the asymmetric distribution of cytoplasmic fate determinants, but also sets the physical properties of the cytoplasm through a distinct, cytoskeleton-dependent mechanism. This establishes mesoscale cytoplasmic properties as an additional dimension of developmental patterning, through which individual cells acquire distinct physical states within minutes. The development of uGEMs now provides an opportunity to investigate the mechanisms underlying this regulation and determine whether these physical differences influence cell fate and function across development and ageing.

## Materials and Methods

### Worm strains and maintenance

*C. elegans* strains were maintained at 20 °C on nematode growth medium (NGM) plates (Brenner 1974) seeded with OP50 E. coli.. Strains used in this study are listed in supplements.

### Transgenic strain construction

Sequences for GEMs (Delarue et al. 2018; Hernandez et al. 2024) and mStayGold (Ivorra-Molla et al. 2024) were codon optimised for *C. elegans* germline expression (Fielmich et al. 2018) using https://wormbuilder.org/transgenebuilder/. These sequences were inserted into custom plasmids based on pHygG2 or pHygR2 (Nonet 2023), containing either the *mex-5* or *mesp-1* promotor and *tbb-2* or *fbf-2* 3ʹUTR. All transgenes made in this study are single-copy chromosome V insertions.

Transgene sequences, plasmids and strain genotypes are fully listed in Supplementary Files.

### Microinjections and screening

NM5946 (chromosome V landing site) hermaphrodites were injected with constructed plasmid (50 ng/μL) as previously described (Gibney et al. 2023; Nonet 2023). Hygromycin were added after 2 to 3 days to select for transformants and transgenic worms were homozygosed in F3s. Transgenic worms were crossed with cre-expression strain NM6024 to remove the pharynx marker, hygromycin resistance and plasmid backbone.

### Brood size and embryonic lethality

Young adult hermaphrodites were picked individually to fresh NGM plates seeded with OP50 and left at 25°C for 24 h. The adults were then removed and the embryos laid on each plate were counted to give the brood size. Plates were returned to 25°C for a further 24 h and the proportion of embryos that had hatched was scored as embryonic viability. 3 worms were scored for each strain, with N2 as the wild-type reference (Fig. S1d).

### RNA interference

RNAi was performed by feeding, based on the method of (Fire et al. 1998). Briefly, HT115 E. coli was transformed with L4440 or T444T plasmid (Sturm et al. 2018) modified to contain 500-1000 bp of the target gene (Sequences in Supplementary Data). These RNAi feeding bacteria were grown in Luria broth with ampicillin (100 µg ml⁻¹) at 37 °C on a 200-rpm shaker for 14–16 hours. Liquid culture was seeded 500 μL per RNAi plate (NGM plates supplemented with 50 µg ml⁻¹ ampicillin and 1 mM IPTG). Plates were allowed to dry at 37 °C overnight. L4s were picked onto RNAi plates and then incubated at 25 °C for 18-24 hours before imaging. For experiments using *tbb-2 3ʹUTR* worm strains, mStayGold(RNAi) culture was mixed with the other RNAi cultures in 1:1 ratio before seeding. For *fbf-2 3ʹUTR* worm strain, mStayGold(RNAi) was not required. To ensure effectiveness even when diluted, all RNAi knockdown efficiencies were tested with mStayGold(RNAi) culture included in the mixture. The RNAi clones used in this study target *par-2, par-6, mex-5/6, meg-3/4, nmy-2, mel-11, cyk-1, arx-2, zen-4, pie-1, pos-1 and perm-1*, in addition to mStayGold; the empty L4440 vector was used as the control.

### Embryo mounting

For standard imaging, worms were dissected in M9 buffer. Embryos were mounted on a 2% freshly made agar pad. For optimal imaging, an eyelash tool was used to orient embryos so they laid in the vertical direction of the light-sheet microscope camera. For eggshell removed blastomeres and permeabilised embryos, cells were mounted on a slide with sticky SecureSeal spacer (see below).

### Eggshell removal

Eggshell removal was performed based on the method of (Davies et al. 2018). Worms on overnight RNAi plates were dissected in 0.7X egg salt buffer. One-cell embryos were put in bleaching solution (5M KOH, 11-15% NaClO; 1:1 mix) for 2 min to weaken the eggshell.

Embryos were transferred to Shelton’s growth media (SGM) (Shelton and Bowerman 1996) and washed 3 times, then transferred onto a coverslip with a SecureSeal™ spacer. Embryos with weakened eggshell were pipetted to remove the eggshell by a fine tip glass pipette, before the slide was added to seal the chamber. Unbleached embryos (mock), and bleached embryos but without eggshell removal (bleach-control) were compared with eggshell removed embryos (eggshell-removed).

Treatment groups are compatered wit.

### Drug treatment

For drug treatments, stock solutions of latrunculin A (Tocris Bioscience, CAS: 76343-93-6), nocodazole (Sigma, CAS: 31430-18-9) and taxol (Tocris Bioscience, CAS: 33069-62-4) were prepared in DMSO and diluted into 0.7× egg salt buffer immediately before use. Final concentrations were 50 nM and 500 nM latrunculin A (0.01% DMSO), 1 µg ml⁻¹ and 10 µg ml⁻¹ nocodazole (0.1% DMSO) and 5 ng ml⁻¹ and 50 ng ml⁻¹ taxol (0.0005% DMSO); an equivalent volume of DMSO alone served as the control. Embryos were mounted in a sealed spacer at 23 °C before and during imaging. For Fig. S6a–c, permeabilised embryos were mounted on a 1% freshly made agar pad diluted with 0.7× egg salt buffer.

### GEMs in vitro experiment

Gravid worms were washed from NGM plates with deionised water and collected in a 1.5 ml centrifuge tube. The worms were homogenised using ball bearings and a bead beater and the mix filtered through a silica PCR purification column (NEB Monarch) by centrifugation at 10, 000 g. to remove animal debris. The flow through was collected diluted into different concentrations of glycerol and sealed in a SecureSeal imaging chamber between a coverslip and a slide.

### Lattice light-sheet microscopy

A ZEISS Lattice Lightsheet 7 microscope, equipped with a water immersive detection optics (44.83/1.0, scaling: 0.145 µm X 0.145 µm), with an illumination objective (13.3x/NA 0.44) and detection objective (44.83x/NA 1.0). A 100 µm X 1800 nm light-sheet was used for uGEMs imaging and all imaging was performed at 23 °C. The uGEMs were imaged using the GFP channel, using the full area of the camera chip (Hamamatsu ORCA-Fusion) and no binning. Images were acquired using 80% −100% laser intensity (488nm), with 3 ms exposure and 5 ms intervals for 20 s per acquisition.

After uGEMs time-series acquisition, red-channel images (561 nm laser excitation) were acquired for strains containing red markers (e.g., mCherry::PH and mCherry::His-58), and brightfield images for strains lacking mCherry, for subsequent segmentation.

For figures where no mStayGold(RNAi) was performed, embryos were mounted at the early one-cell stage and repeatedly imaged until late four-cell stage or eight-cell stage. For strains that required mStayGold(RNAi), embryos were mounted at different stages and imaged fewer times.

### Widefield microscopy

Fluorescence images in Fig.S4, S5 were acquired on Zeiss Apotome widefield microscope using an air objective (20X/NA 0.8) with FITC and Rhodamine filter sets.

### Confocal microscopy

Images in Fig. 4a were acquired using a Zeiss LSM 980 microscope equipped with an Airyscan detector and an oil immersive objective (63X/1.4, scaling: 0.09 µm X 0.09 µm). PGL-1::GFP and mCherry::MEX-5 were excited at 488 nm and 561 nm, respectively. Images were acquired in LSM Plus mode using 2% laser power at 488 nm and 5% laser power at 561 nm. A z-stack comprising 16 optical sections with a 1 µm z-step was collected. Max-intensity projections were generated for illustration.

### Particle tracking

Images were saved in Carl Zeiss Image Data File (CZI) and converted into TIFF format using Fiji (Schindelin et al. 2012). All images were analysed using Python code on the Visual Studio Code (VS Code) platform.

Single uGEMs tracking was implemented using the TrackPy library in Python (Allan et al. 2023). Filtering settings were optimised such that individual trajectories were linked with a memory of 0 frames and filtered for a minimum length of 20 continuous frames to analysis of fluctuations in background noise and ensure statistical robustness.

### Rheological analysis

The mean-square displacement (MSD) for each trajectory was calculated as:

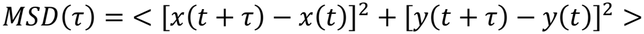

where (x(t)) and (y(t)) represent the particle coordinates at time (t), (τ) is the lag time, and the angle brackets denote averaging over all possible time origins.

Microrheological parameters were extracted from the MSD curves of individual particle trajectories following the power-law description of passive microrheology. The MSD was assumed to follow a power-law relationship:

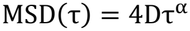

where: (D) is the diffusion coefficient, (α) is the diffusional exponent, (τ) is the lag time.

To determine these parameters, the first 10 lag-time points (5-50 ms) of the MSD curve were fitted linearly in logarithmic space:

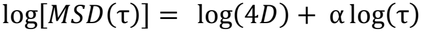

The slope of the fit corresponds to the diffusional exponent (α), while the intercept yields the diffusion coefficient D. Diffusive behaviour was classified according to the value of (α): (α = 1): normal Brownian diffusion, (α < 1): subdiffusion, (α > 1): superdiffusion.

Static localisation error was estimated from ensemble-averaged MSD curves (Savin and Doyle 2005). Three-parameter nonlinear least-squares fitting was used to estimate effective diffusion coefficient (D_eff_), diffusional exponent (α) and intercept (E) caused by static error:

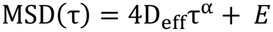

The measured MSD can be expressed as:

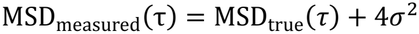

where: (σ) is the static localisation error, (4σ^2^) represents the offset introduced by imaging noise in two-dimensional tracking.

Parameters (D_eff_, α) from the NLLS fitting were taken as the corrected parameters for the final results.

### Embryo segmentation

For multilayer inner-outer segmentation (Fig. 2a), we fitted the trajectories into an ellipse representing the embryo, and segmented into six concentric regions of equal width. For multilayer anterior–posterior segmentation, (Figure 2b) raw images were manually checked to identify anterior and posterior, and the embryo was then segmented into six regions along the axis. For cell type segmentation, we applied manual segmentation for every image.

## Acknowledgements

We thank Tim Hawkins, Joanne Robson, Lydia Kitchen and Rebecca Manning from Durham Bioimaging Facility for microscopy support; Helen Siddle and Shuaishuai Wang for technical support; Keith Lindsay and Chunli Chen for establishing the CSC collaboration; Julie Canman and Miguel De Lucas Torres for reagents; Mark Leake for discussion and all members of the Davies lab for helpful discussions. Acquisition of the Lattice Lightsheet 7 was funded by BBSRC grant BB/X019578/1. Some strains were provided by the CGC, which is funded by NIH Office of Research Infrastructure Programs (P40 OD010440). pHygG2 and pHygR2 were gifts from Michael Nonet (Addgene plasmids #200066 and #200072). This research was funded by BBSRC grant UKRI1898 (TD), Durham University (YP, HC, TD), the Chinese Scholarship Council (YP), National Natural Science Foundation of China 32350610255 (DT).

## Author Contributions

YP and TD conceived and designed the study; YP created all the *C. elegans* strains and performed all of the experiments; YP generated the analysis software and performed the analysis; HC made an RNAi plasmid used in this study; YP, AA-R and TD supported methodology development; YP and DT contributed to software packaging; YP and TD wrote the original manuscript; All authors reviewed and edited the manuscript; Conflict of Interest: None

## Data availability

Data and codes will be available on GitHub and Zenodo upon publication.

## Supplementary information

**Figure S1.**
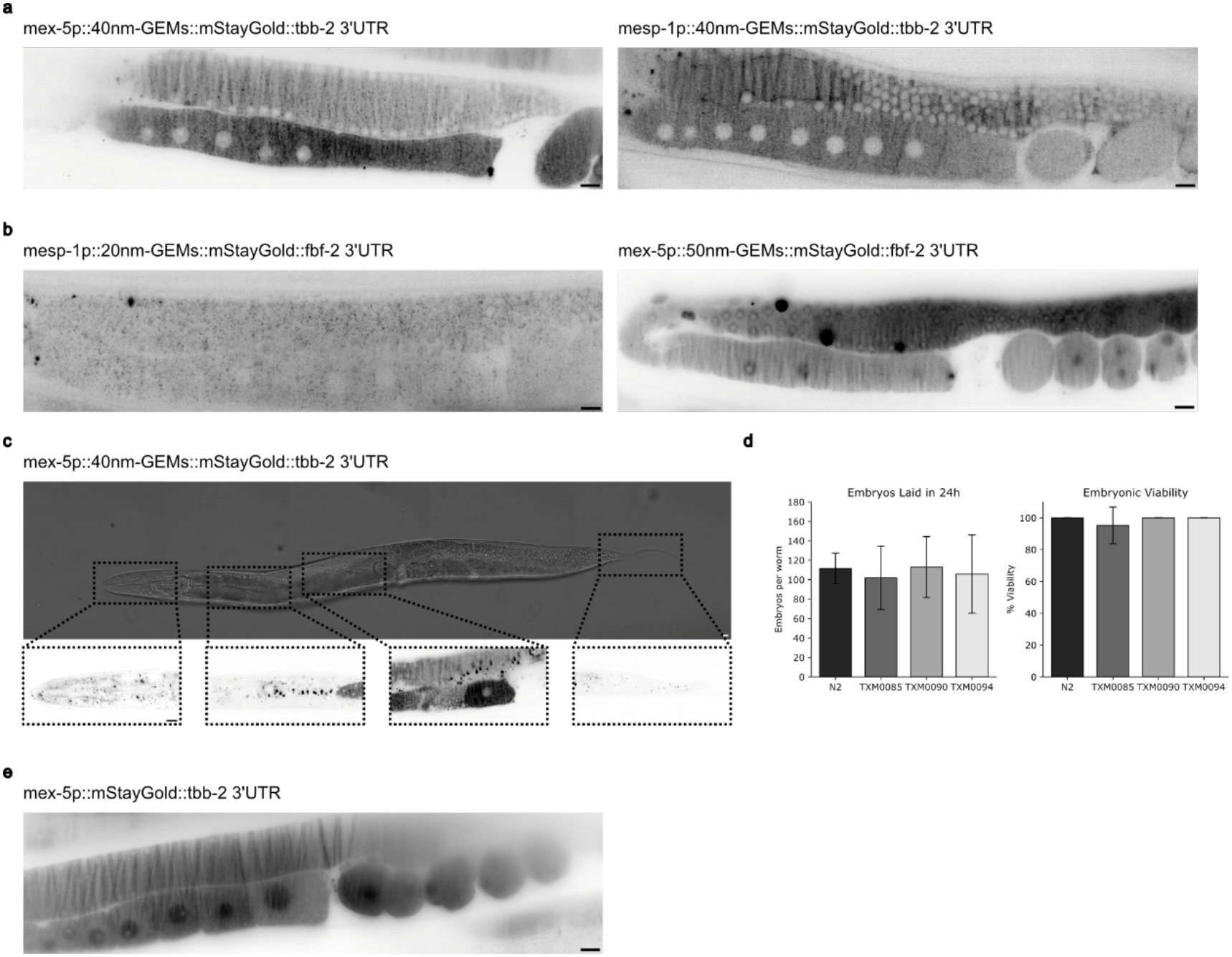
uGEM expression in the germline and physiological characterisation of transgenic animals. **a**, Fluorescence images of the germline of animals expressing 40 nm uGEMs from the *mex-5* promoter (left) or the *mesp-1* promoter (right), each with the *tbb-2* 3ʹUTR. **b**, Fluorescence images of animals expressing 20 nm uGEMs from the *mesp-1* promoter (left) and 50 nm uGEMs from the *mex-5* promoter (right), each with the *fbf-2* 3ʹUTR. **c**, Adult animal carrying the *mex-5p::40nm-GEMs::mStayGold::tbb-2 3ʹUTR* transgene; boxed regions are shown at higher magnification below and illustrate inheritance of uGEMs into adult tissues. **d**, Embryos laid per worm over 24 h (left) and embryonic viability (right) for the wild-type N2 strain and the uGEM-expressing strains TXM0085 (20 nm), TXM0090 (40 nm) and TXM0094 (50 nm) (n = 3 per strain; error bars, s.t.d.). **e**, Fluorescence image of an animal expressing mStayGold without a GEM scaffold from the *mex-5* promoter with the *tbb-2* 3ʹUTR. Scale bars, 10 µm.

**Figure S2.**
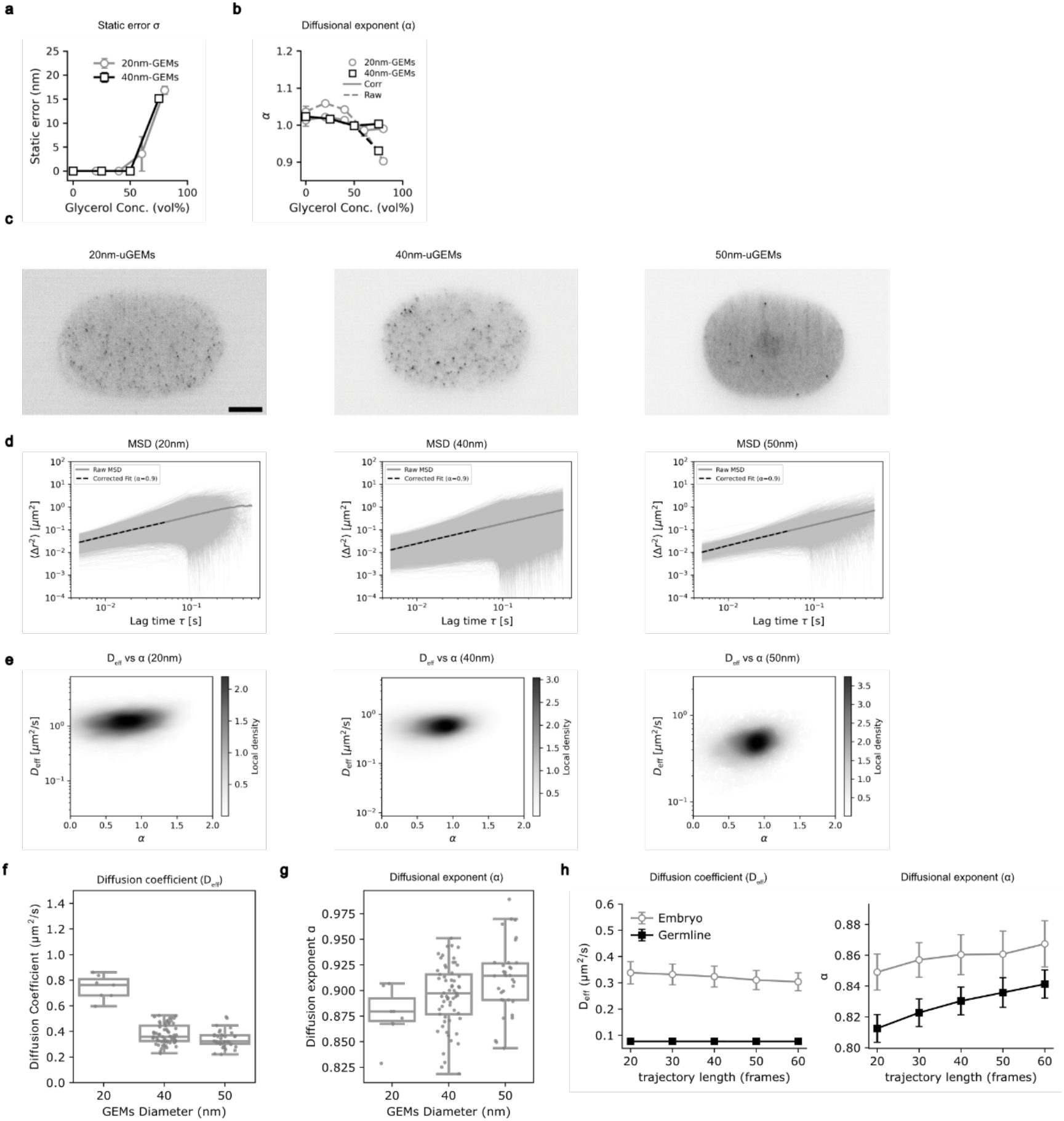
Characterisation of uGEM diffusion, static localisation error and probe size in vitro and in embryos. **a**, Estimated static localisation error (σ) for 20 nm and 40 nm uGEMs across glycerol concentrations. **b**, Diffusional exponent α before (dashed lines) and after (solid lines) correction for static localisation error; circles and squares denote 20 nm and 40 nm uGEMs, respectively. **c**, Fluorescence images of one-cell embryos expressing 20 nm (left), 40 nm (centre) and 50 nm (right) uGEMs after mStayGold(RNAi) to reduce background. **d**, MSD curves for the corresponding probe sizes; faint lines show individual-trajectory MSDs, solid lines ensemble MSDs and dashed lines fits corrected for static localisation error. **e**, Joint distributions of single-trajectory D_eff_ and α for each probe size, shaded by local density. **f,g**, Distributions of D_eff_ (f) and α (g) for each probe size. **h**, D_eff_ (left) and α (right) as a function of analysed trajectory length for embryos and germline; error bars, s.t.d. Glycerol concentrations are volume percentages. n = 7 (20 nm), 61 (40 nm) and 33 (50 nm) embryos. Scale bar, 10 µm.

**Figure S3.**
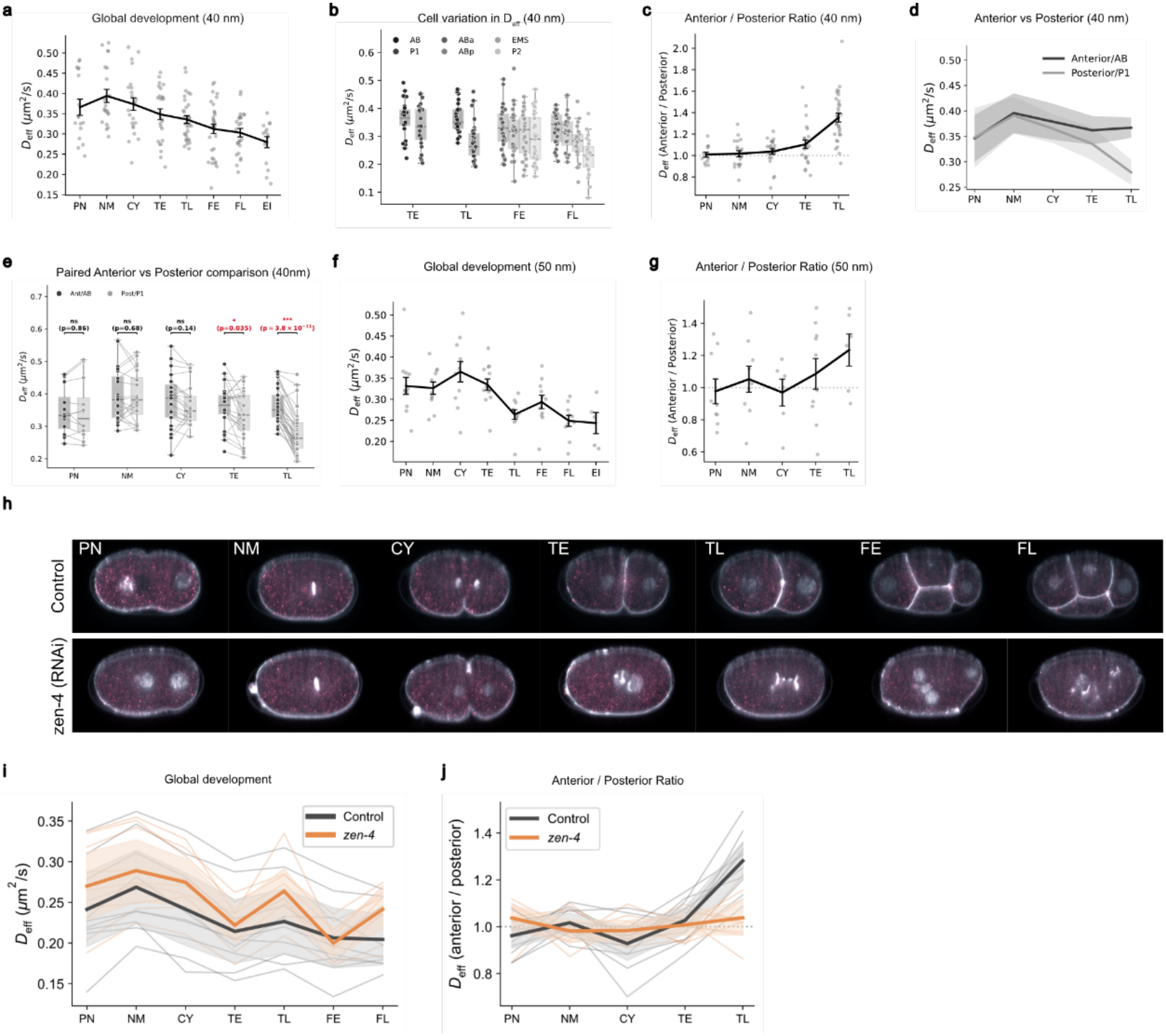
Additional uGEM datasets and the effect of blocking cytokinesis with *zen-4(RNAi)*. **a–e**, Additional 40 nm uGEMs dataset expressed from the *tbb-2* 3ʹUTR and imaged after mStayGold(RNAi). **a**, Whole-embryo D_eff_ across development. **b**, Cell-resolved D_eff_ at TE, TL, FE and FL. **c**, Anterior-to-posterior D_eff_ ratios; the dotted line marks a ratio of 1. **d**, Anterior/AB and posterior/P1 D_eff_ profiles. **e**, Paired anterior–posterior comparisons at PN, NM, CY, TE and TL; exact P values are shown (two-sided paired t-tests; error bars, s.t.d.). **f,g**, Whole-embryo D_eff_ (f) and anterior-to-posterior D_eff_ ratio (g) across development for the additional 50 nm uGEM dataset expressed from the *tbb-2* 3ʹUTR. **h–j**, Fluorescence images of control and *zen-4(RNAi)* embryos at each developmental stage (h), and whole-embryo D_eff_ (i) and anterior-to-posterior D_eff_ ratio (j) for the two groups. Developmental stages are pronuclei (PN), nuclear-envelope breakdown and metaphase (NM), cytokinesis (CY), early two-cell (TE), late two-cell (TL), early four-cell (FE), late four-cell (FL) and eight-cell (EI). Thin lines are individual embryos; shaded bands are 95% CI. n = 11 (Control) and 10 (zen-4) embryos. Scale bar, 10 µm.

**Figure S4.**
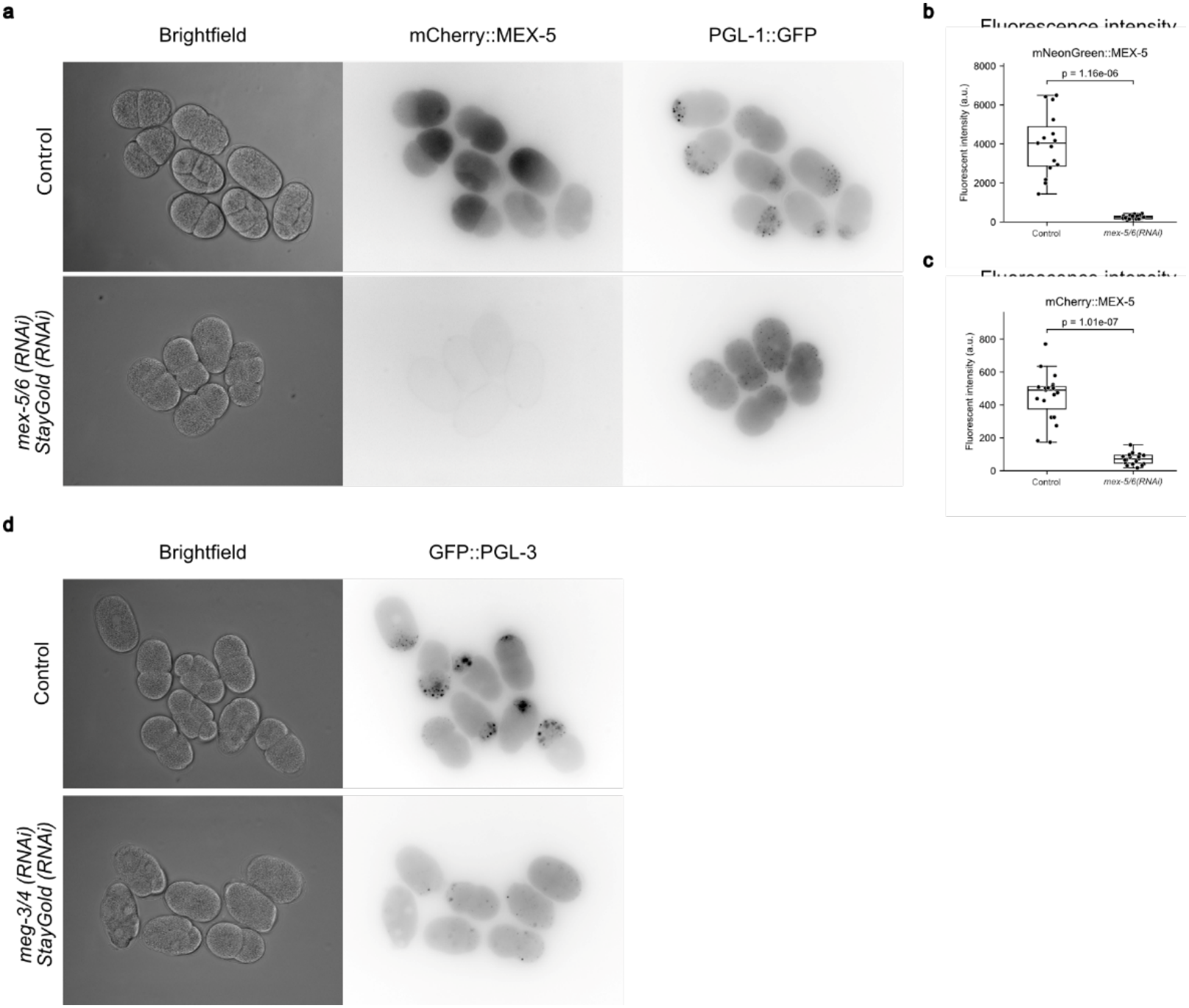
Validation of the *mex-5/6(RNAi)* and *meg-3/4(RNAi)* knockdowns. **a**, Fluorescence and brightfield images of embryos from the JH2840 reporter strain fed on L4440 or *mex-5/6(RNAi)* bacteria, showing mCherry::MEX-5 and PGL-1::GFP. **b,c**, Quantification of mNeonGreen::MEX-5 (b) and mCherry::MEX-5 (c) fluorescence per embryo; exact P values are shown (two-sided t-tests). **d**, Brightfield and GFP::PGL-3 images of control and *meg-3/4(RNAi)* embryos, showing loss of detectable P granules after *meg-3/4*(RNAi). Scale bars, 10 µm.

**Figure S5.**
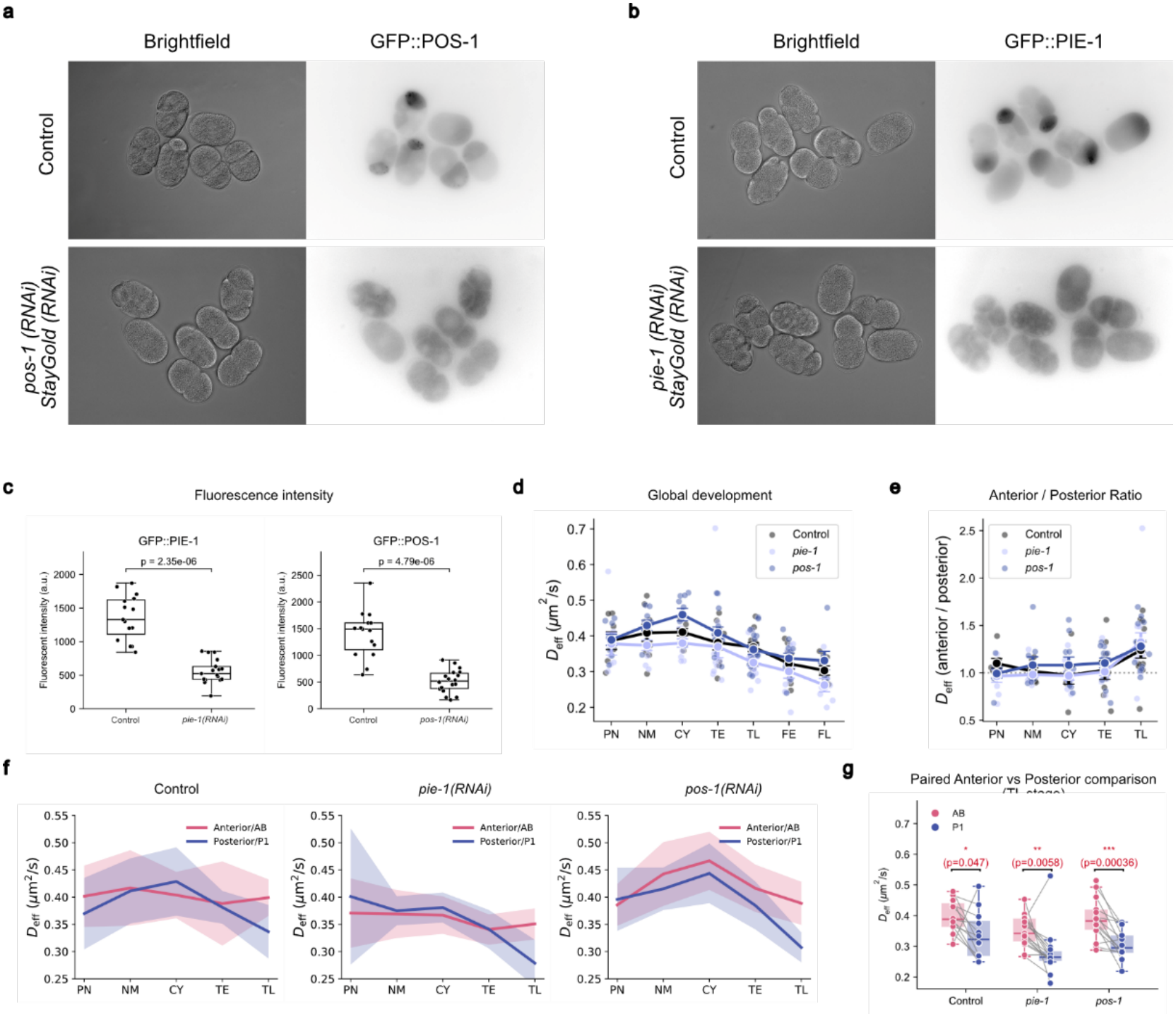
Depletion of the posterior fate determinants PIE-1 and POS-1 does not abolish the anterior–posterior diffusion asymmetry. **a,b**, Fluorescence and brightfield images of control, *pos-1(RNAi)* (a) and pie*-1(RNAi)* (b) embryos expressing GFP::POS-1 or GFP::PIE-1. **c**, Quantification of GFP::PIE-1 (left) and GFP::POS-1 (right) fluorescence per embryo; exact P values are shown (two-sided t-tests; number of fields given in the figure). **d**, Whole-embryo D_eff_ across development for control, *pie-1(RNAi)* and *pos-1(RNAi)* groups. **e**, Anterior-to-posterior D_eff_ ratios for the same groups; the dotted line marks a ratio of 1. **f**, Anterior/AB and posterior/P1 D_eff_ profiles for each group. **g**, Paired AB–P1 D_eff_ at TL; exact P values are shown (two-sided paired t-tests; error bars, s.t.d.). n = 7 (control), 10 (*pie-1(RNAi)*) and 8 (*pos-1(RNAi)*) embryos. Developmental stages are pronuclei (PN), nuclear-envelope breakdown and metaphase (NM), cytokinesis (CY), early two-cell (TE), late two-cell (TL), early four-cell (FE) and late four-cell (FL). Shaded bands are 95% CI. Scale bars, 10 µm.

**Figure S6.**
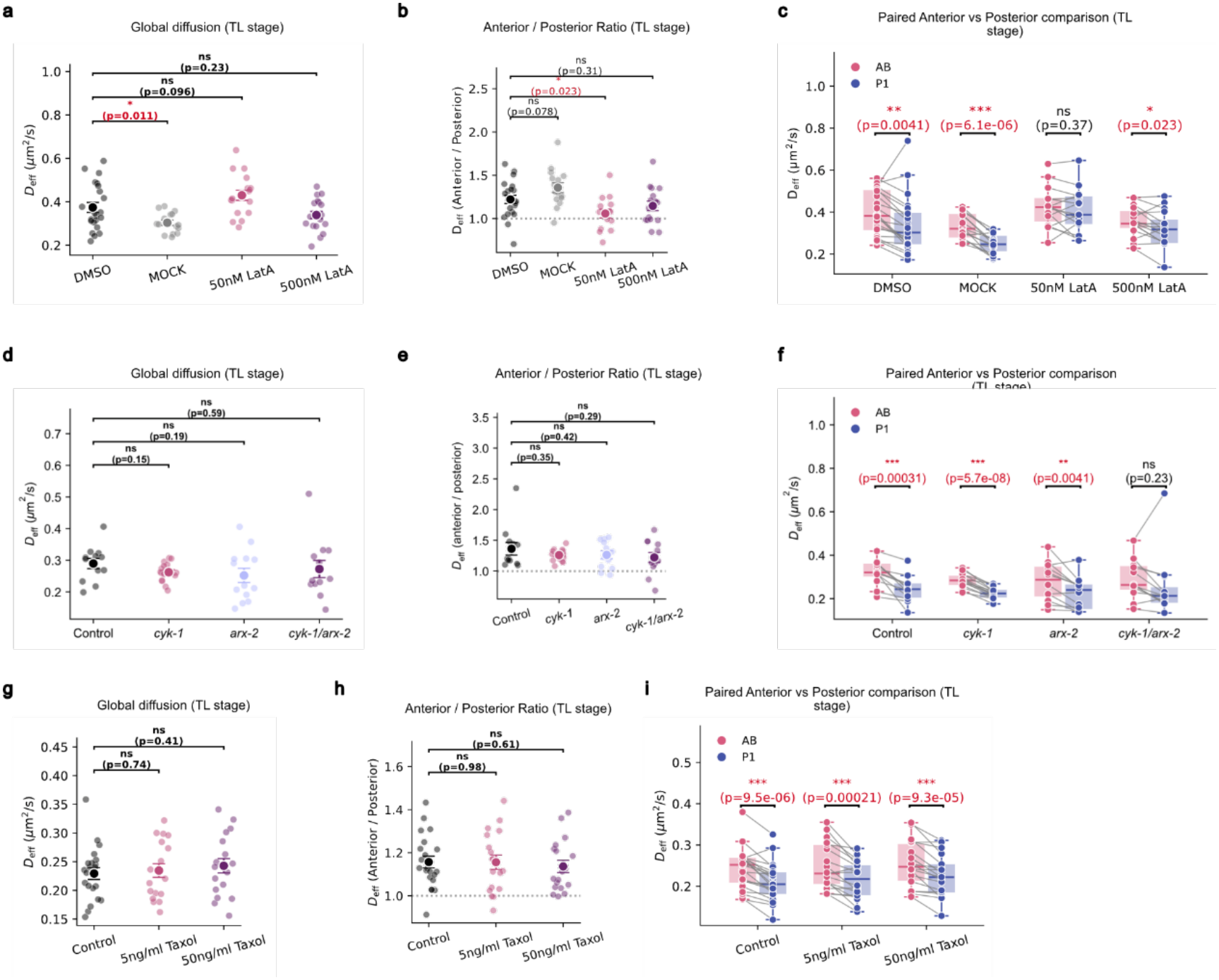
Latrunculin A on permeabilised embryos, actin nucleators and taxol. **a–c**, Late two-cell D_eff_ (a), anterior-to-posterior D_eff_ ratio (b) and paired AB–P1 D_eff_ (c) in permeabilised embryos mounted on a 0.7× egg-salt agar pad and treated with DMSO, or 50 nM or 500 nM latrunculin A or MOCK (non-permeabilised control). **d–f**, As in a–c, for control, *cyk-1(RNAi)*, *arx-2(RNAi)* and *cyk-1/arx-2(RNAi)* embryos. **g–i**, As in a–c, for control, 5 ng ml⁻¹ and 50 ng ml⁻¹ taxol-treated embryos. Exact P values are shown throughout; comparisons between conditions (a, b, d, e, g, h) are two-sided Welch’s t-tests and paired AB–P1 comparisons (c, f, i) are two-sided paired t-tests (error bars, s.d.). Horizontal dotted lines mark a ratio of one. n = 15 (non-permeabilised control), 22 (DMSO), 19 (50 nM latrunculin A) and 19 (500 nM latrunculin A); n = 12 (Control), 15 (*cyk-1(RNAi)*), 13 (*arx-2(RNAi)*) and 12 (*cyk-1/arx-2(RNAi)*) embryos; n = 21 (control), 18 (5 ng ml⁻¹) and 18 (50 ng ml⁻¹) embryos for taxol. Scale bars, 10 µm.

**Figure S7.**
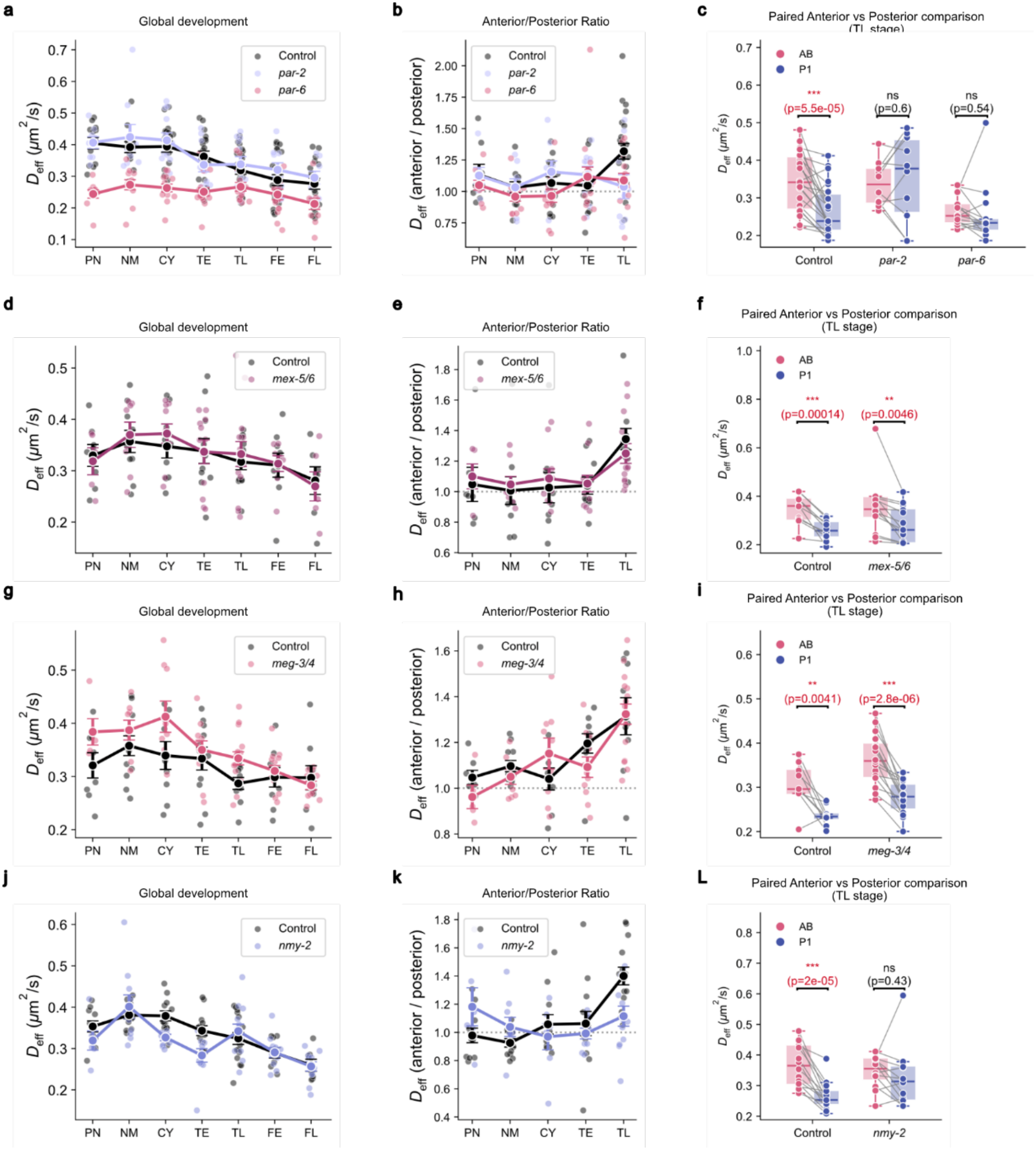
Summary of the diffusion and asymmetry phenotypes across all RNAi perturbations in *tbb-2 3ʹUTR* strains. **a–c**, Whole-embryo D_eff_ across development (a), anterior-to-posterior D_eff_ ratios (b) and paired AB–P1 D_eff_ at TL (c) for control, *par-2(RNAi)* and *par-6(RNAi)* embryos. **d–f**, As in a–c, for control and *mex-5/6(RNAi)* embryos. **g–i**, As in a–c, for control and *meg-3/4(RNAi)* embryos. **j–l**, As in a–c, for control and *nmy-2(RNAi)* embryos. Exact P values are shown in c, f, i and l (two-sided paired t-tests; error bars, s.t.d.). Developmental stages are pronuclei (PN), nuclear-envelope breakdown and metaphase (NM), cytokinesis (CY), early two-cell (TE), late two-cell (TL), early four-cell (FE) and late four-cell (FL). Horizontal dotted lines mark a ratio of 1.

## Supplementary Videos

Supplementary Video 1, 40 nm uGEMs in the C. elegans germline (100 Hz).

Supplementary Video 2, 40 nm uGEMs in the C. elegans embryo (200 Hz, 10 min).

Supplementary Video 3, 40 nm uGEMs in water and in glycerol solutions (stitched).

## Supplementary xlsx file

Supplementary xlsx file 1, Worm strains Supplementary xlsx file 2, codon-optimised sequences

